# Raising limpets on the bench: A record of reproduction and development in *Crepidula atrasolea* (Gastropoda: Calyptraeidae)

**DOI:** 10.64898/2026.12.04.771487

**Authors:** H. Kiflay, D. Conlon, L. Dyson, L. Buckles-Whittle, M. Lesoway, N.B. Webster

## Abstract

The slipper snail *Crepidula atrasolea* is growing as a promising model mollusc in developmental, evolution, and biomineralization studies. Here, we expand on existing husbandry methods using life-history data collected over more than two years from a simple Petri dish-based system that requires no specialized aquarium infrastructure or equipment.

We tracked reproduction, development, growth, and survival over 766 days while maintaining animals at either 22°C or 27°C. Females produced broods throughout the year, laying a new brood more frequently (18 d vs. 22 d) and with reduced hatching times (24 d vs. 22 d) when reared in the warmer 27°C incubator compared to the 22°C room temperature benchtop. We noted that larger females generally produced more egg capsules per brood (#/brood) but more slowly than smaller females, whereas older females laid fewer egg capsules more slowly than younger females.

We also tested techniques that are essential for expanding developmental experiments for this model organism, including raising embryos outside their protective egg capsules. Successful embryo culture depended primarily on maintaining sterile conditions and minimizing disturbance. Gelatin-coated culture dishes produced the best hatching success, and untreated bleach-cleaned dishes performed surprisingly well, especially compared to new plastic. Finally, we developed a practical developmental staging key to improve consistency in embryo staging.

By combining inexpensive husbandry methods with quantitative life-history data and improved embryo-culture protocols, this study helps establish *C. atrasolea* as a practical and accessible molluscan model for research and teaching.

## 1 | INTRODUCTION

The majority of biological research is limited to a select few model organisms which have formed the basis of our understanding. Molluscs encompass the second-most morphologically diverse group after arthropods yet lack true ‘model organisms’ to build our understanding of their development, evolution, or ecology. Part of this struggle comes from the vast diversity (90 000+ species) and disparity of this clade; how do you unite worm-like aplacophorans, complex cephalopods, and sessile bivalves? Understanding the basis for this diversity of body plans can lead to insights about the evolution of novel structures such as the shell, as well as broaden our understanding of the diversity of developmental and genetic mechanisms.

Recent work in the evo-devo community has been developing the subtropical black-footed slipper snail *Crepidula atrasolea* Collin 2000 (Gastropoda: Calyptraeidae) as a leading research organism (Henry et al. 2010, 2017, 2020, Lyons & Henry 2022). Although relatively newly described, *C. atrasolea* has the potential to use developmental, life-history, genetic, and other data from its long-studied temperate congener *C. fornicata* L., whose development was first described by Conklin (1897) (Henry & Lyons 2016). This, in conjunction with the ease and low-cost of modern molecular tools, can allow us to choose a specific species wisely even without a long scientific history.

*Crepidula atrasolea* has several features that make it a good candidate for leading molluscan research. They reproduce year-round with a relatively short life cycle (4-6 months from egg to egg), and as a subtropical species can be raised at room temperature (20-27 °C), either in large efficient automated aquaria (Henry et al. 2020) or in compact, simple bench top Petri dishes (Lopez-Anido et al. 2024, Batzel et al. 2025). They will also happily survive and reproduce in artificial sea water and filter-feed on commercial algae. Critically for marine invertebrate models, they have direct development; they hatch as juveniles and thus do not require specific cues for settlement or metamorphosis.

Specifically for genetics and development, their eggs are large enough for manipulation (∼315-355 µm) and there is a growing collection of genomic resources including published transcriptomes (Henry et al. 2017, Lopez-Anido et al. 2024) and a soon-to-be-published sequenced genome (D, Lyons, pers. comm.). For biomineralization studies, the thin, flat, plain, nearly transparent shell makes a great ‘control’ shell. When grown on a transparent surface, many of the organs are visible, so several behaviors can be observed including feeding, brooding, mating, and heart rate, which is not possible in most shelled organisms (Fig. 1AB). This is especially true in smaller snails with a more transparent shell. This is great for physiology work, organism-level studies, and makes this species accessible as a teaching model.

**Figure 1.**
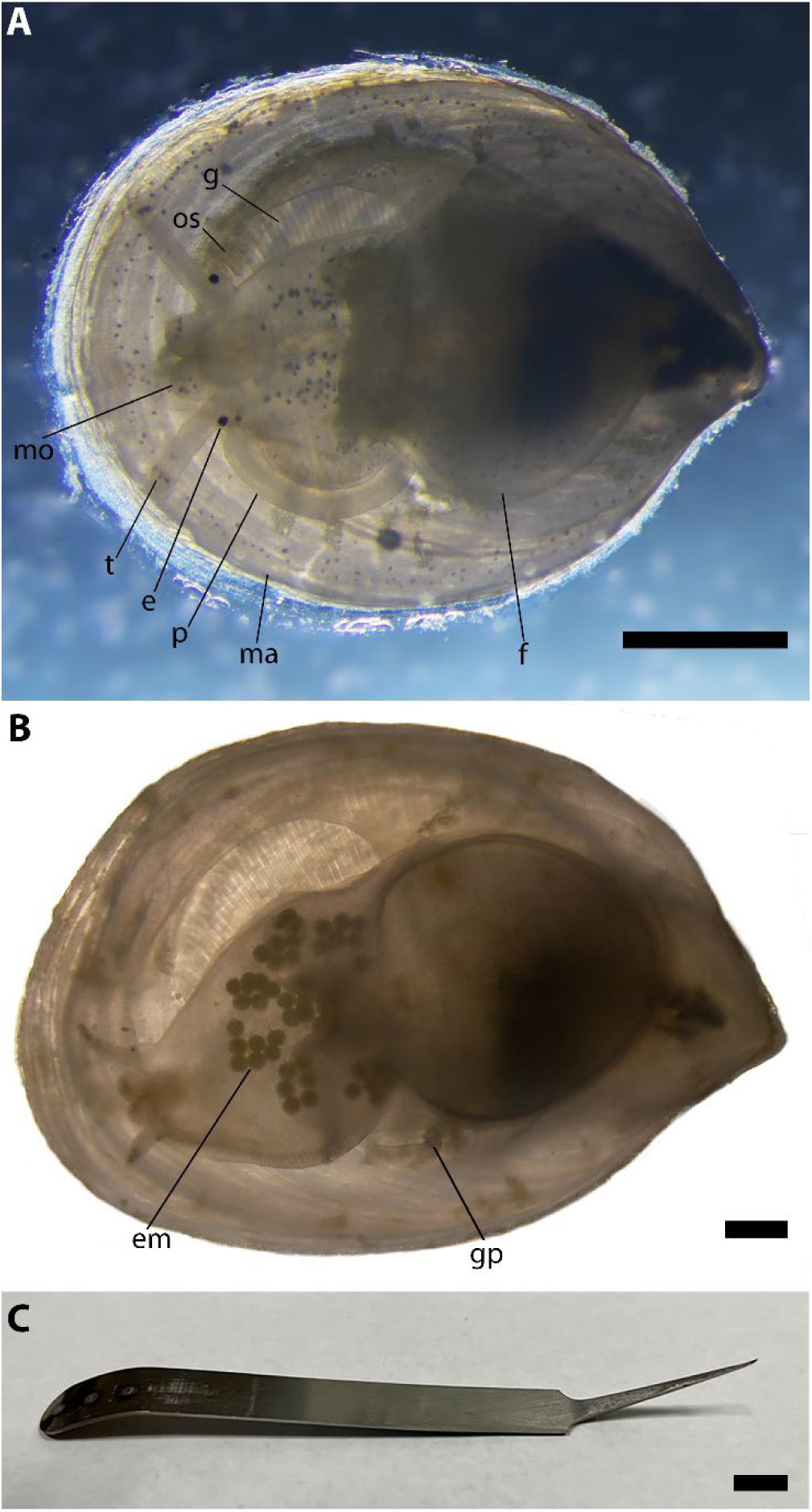
C. atrasolea and flipping tool. A) Male C. atrasolea, ventral, 4.4 cm long. B) Female C. atrasolea with zygotes, ventral, 12.5 cm long. C) Flipper tool. e: eye; em: embryo; f: foot; g: gill; gp: genital pore; ma: mantle; mo: mouth; os: osphradium; t: tentacle; scale bars: 1 cm.

To further improve the utility of *C. atrasolea* as an emerging model for development and biomineralization, we collected a range of life-history data to optimize existing protocols for husbandry (Henry et al. 2010, 2017, 2020, Lyons & Henry 2022). We analyzed over 2 years of data to develop reproducible methods for other labs to use *C. atrasolea* as a simple table-top mollusc for research or teaching. Our goal is to advance *C. atrasolea* as an accessible marine model organism that can be maintained far from ocean sources, as well as a key resource for intensive molluscan research in a wide range of fields.

## 2 | METHODS

### 2.1 Husbandry

#### 2.1.1 Adults

Founder adult *Crepidula atrasolea* for our population came from the population maintained by Dr. Deirde Lyons at the Scripps Institution of Oceanography, but the population was originally collected from Smithsonian Marine Station at Fort Pierce, FL (Henry et al. 2017). As an intertidal species they can be shipped ‘dry’ in wet paper towels and are relatively resilient to temperature fluctuations.

Adult snails were raised in 90 mm lidded Petri dishes. Throughout the two years, the number of females ranges from 5 to 16 per dish, averaging 10 females, with generally an equivalent number of males. Petri dishes were filled halfway with Filtered Artificial Sea Water (FASW); too much water would seal the lid and reduce oxygenation. Salinity was maintained at 32-34 ppt with ∼39 g/L Reef Crystals (Instant Ocean) dissolved in reverse osmosis filtered water, and pH was set to 8.2 – 8.4 pH with 1M NaOH prior to filtration. FASW was vacuum filtered with a 0.45 µm filter, mostly to remove precipitates from the salts. For embryos, hatchlings, and other conditions requiring sterile water, FASW was filter-sterilized with a 0.22 µm filter in an autoclaved vacuum filtration setup.

Snails were fed 7 days/week with 200 µL of Phyto-Feast live (Reef Nutrition, USA), just after a daily FASW change. Snails were maintained in the same Petri dishes throughout, and those were gently brushed clean weekly to remove stuck algae and waste; small amounts of build-up was not an issue for the adult snails. Initially snails were maintained at 27 °C until an incubator failed, and were then maintained at 22°C.

#### 2.1.2 Collecting eggs and rearing embryos

Collecting embryos followed Henry et al. (2017) with a few changes in this delicate process. A flipping tool to detach snails from the substrate was constructed by splitting a set of old fine forceps (Dumont #5) in half then bending them into an ‘S’ shape (Fig. 1C). Egg capsules were often attached to the surface of the Petri dish and could be detached easily with fine forceps grabbing the fine attachment threads, although extreme care is needed if the egg capsules are attached to the female’s foot instead.

Juvenile snails had a very low survival rate in the large adult Petri dishes, so larvae were removed from their mother no later than ‘late veliger’ stage and were reared separately until hatching (exiting the egg capsule). Snails generally hatched on their own, and if not, a vigorous water change generally released them, but they could be manually released from their egg capsules with fine forceps. We found that hatchlings survived at least 1 week without feeding, so egg capsules were checked twice weekly for juveniles.

Embryos were reared within their egg capsules in 35 mm Petri dishes filled halfway with P/S-FASW (Penicillin-Streptomycin in 0.22 µm FASW) made with Penicillin G potassium salt (working concentration: 60 µg/mL; J63901, ThermoFisher Scientific) and Streptomycin Sulfate (working concentration: 200 µg/ml; BP910-50, ThermoFisher Scientific). When intact, the egg capsules themselves prevented infection or invasion by protists and P/S-FASW was therefore not necessary prior to hatching. However, we found antibiotics increased hatchling survival rate afterwards by keeping the dishes cleaner. Petri dishes were maintained in a ‘humidity chamber’; a sealed sandwich container (Sistema 450 mL Sandwich box) with a rolled paper towel wetted with distilled water to maintain humidity and reduce evaporation. P/S-FASW was changed weekly until snails hatched.

#### 2.1.3 Rearing embryos outside of the egg capsule

Embryos of *C. atrasolea* are robust when maintained within their egg capsule; they can even survive short periods of time exposed to air, as long as the weight of the capsule does not crush the embryos. In contrast, the embryos are extremely delicate once removed from the egg capsule and are very difficult to raise successfully. However, rearing eggs outside of capsules may be necessary for manipulations and studies of development. We raised embryos under a number of conditions to determine the most reliable way to raise *C. atrasolea* to juveniles without the egg capsule.

The most critical aspect was to maintain sterility throughout the process. To that end, everything (fine forceps, Petri dishes, mouth-pipettes) was sterilized prior to use with 70% ethanol, 10% bleach, or autoclaving (Clancy et al. 2023). After sterilization, everything was rinsed 3 times with reverse osmosis water (RO), then 3 times with FASW just prior to use. Prior to being opened, egg capsules that had been removed from the female were rinsed 3 times with FASW in a clean 35-mm Petri dish. We then carefully tore open the egg capsules using 2 pairs of fine forceps (Dumont #5) in a separate, coated (to prevent sticking, see below) 35-mm Petri dish filled with P/S-FASW. Each individual embryo was then moved into individual wells of a 24-well tissue culture plate (Corning, #353047) filled with at least 500 µL of P/S-FASW with a gelatin-coated glass mouth pipette. Once removed from the egg capsule, the embryos are extremely delicate and will rupture if they touch the meniscus or air bubbles. Care is also needed when opening the egg capsule because the capsule walls can crush the embryos while tearing it open.

The second most critical aspect to keep the embryos alive was minimizing handling. Embryos survived best with no water changes and minimal movement/shaking until reaching juvenile stage, although they become more robust by organogenesis, and again by early veliger. We found keeping embryos in a closed dish inside a humidity chamber without water changes or observation increased the chances of survival.

Especially prior to gastrulation, the embryos are very sticky and tend to adhere to whatever surface they are on. This makes it likely for them to tear and lyse. To prevent this, we tried 5 different coating treatments in 24-well dishes: new, rinsed and without coating, and then three coating treatments. ‘New’ dishes (N(biological replicates) = 6; n(total number of embryos) = 84) were only rinsed with FASW after opening. All other coatings were applied to previously used dishes that had been sterilized with 10% bleach for 10 min, soaked overnight in RO water, and rinsed 3 times with RO and 3 times with FASW. ‘Bleached’ dishes (N = 9; n = 88) were used as a control and were not coated further. ‘RainX’ dishes (N = 2; n = 9) were sprayed thoroughly with Rain-X Plastic water repellant spray (Rain-X^®^), soaked for 2 min, wiped dry, then soaked overnight in RO and rinsed 3 times with FASW. Rain-X is a hydrophobic coating that could prevent the embryos from sticking and which has had other surprisingly useful stabilizing functions for delicate ctenophore tissues (Mitchell et al. 2021), but its toxicity and longevity was uncertain. ‘Agarose’ dishes (N = 6; n = 51) were filled with 2% agarose in FASW which we immediately pipetted back out, leaving a thin coat to air dry overnight. Post-drying, dishes were rinsed 3 times with RO. ‘BSA’ dishes (N = 4; n = 36) were coated with 0.1% bovine serum albumin (Cytiva, SH30574.02) the same way as agarose. ‘Gelatin’ coating followed the same protocol as agarose with 0.2% gelatin (Knox^®^ gelatine) with 0.064% Paraformaldehyde (PFA; Electron Microscopy Sciences, 15714) to crosslink the gelatin to the plastic.

While embryo density did not seem to affect survival directly, the risk of contamination seemed to rise with more embryos raised together. With that in mind, we also tried raising embryos in uncoated Terasaki plates (Greiner BioOne #653190) sealed with parafilm so that there was a minimum amount of liquid to carry contamination. We did not try using coatings on these plates because it was difficult to coat the dishes evenly because the small size either increased the likelihood of bubbles that disrupted the even coating, or the coating ended up too thick, pooling in the rounded bottoms and filling the wells.

#### 2.1.4 Rearing Hatchlings

Once embryos hatched, we followed Henry et al (2017) by keeping 1-10 hatchling snails in open 35mm Petri dishes filled to the brim to prevent hatchlings from crawling out or onto the lid of the dish. Salinity was maintained by keeping them in humidity chambers, and water was changed daily. Any hatchlings crawling on the surface tension were knocked down with a tiny paintbrush (size 4/0). Hatchlings were fed daily with 500-800 µL live *Tisochrysis lutea* (T. iso strain) depending on the number of snails in the dish. The largest issue leading to mortality was ciliates, which can multiply quickly and overwhelm hatchlings. To remove most ciliates, juveniles were rinsed vigorously with FASW three times after hatching with a squirt bottle.

The amount of pseudofaeces produced in each dish was used as a rough guide of how much food to feed. A small amount of pseudofaeces was desired to show there was enough food for *ad libitum* feeding without overfeeding. These were identified as thick clumps of algae not individual oval fecal pellets. Overfeeding tended to increase predatory ciliates or decrease water quality. Using the live, swimming T. iso increased survival dramatically over Phyto-Feast live, likely because feeding was more continuous leading to less waste (see Discussion). Phyto-Feast live strips the cilia from the algae to help with preservation. Hatchlings were raised for ∼7 weeks before being transferred into an adult dish not containing their mother (to reduce inbreeding). We found that waiting until they reached a larger size increased their survival rate in the larger adult dishes.

Juvenile dishes were gently brushed clean with a small paintbrush once per week to remove accumulated waste just prior to the daily water change. This was increased to daily if there were signs of infection, protist infestation, or death. Brushes were cleaned with a rinse in 70% ethanol after each cleaning and allowed to air dry completely.

#### 2.1.5 Algae Rearing

*Tisochrysis lutea*, a golden-brown algae, was originally obtained from a culture at Moss Landing Marine Laboratories (California, USA) and was raised in sterile, foam-capped Erlenmeyer flasks with silica-free F/2 medium (Guillard 1975) on a shaker plate under grow-lights (5000K, 685 Lumens, Ecosmart). Algae were collected for feeding at around 1×10^8^ cells/mL, and fresh batches were inoculated at 1:20. At this density, the algae culture was a strong orange color, and measuring cell concentration was not necessary.

Once the algae reached full concentration, they were stored in the dark at room temperature on a shaker.

### 2.2 Marking snails

Female snails were individually tracked with a numbered and coloured ‘bee label’ (Queen Marking Label, Dancing Bee Equipment) attached to the shell with cyanoacrylate (‘Krazy glue’). First, the water was removed from the dish, then the top of the shell was dried with paper towel, ensuring the snail itself remained damp. The label was applied with 1 drop of glue using forceps; any excess glue was immediately removed. The glue was allowed to dry for 5-10min before refilling the Petri dish.

For smaller snails, including 1 day old hatchlings (∼1 mm), we used a drop of non-toxic, quick dry nail polish (QUO beauty Flash Dry, Shoppers Drug Mart) applied with a single eyelash brush (Gosselin 1993). Hatchlings needed to be on a paper towel wet with FASW to maintain moisture, and the shell was dried with the torn and rolled corner of a Kim-wipe.

Nail polish was allowed to dry for ∼1 min before submerging the hatchling. Once the shell was about 2x larger than a bee label, one could be safely applied for better tracking of individuals. Both nail polish and bee labels were very robust and lasted at least 3 years if adhered and dried properly.

### 2.3 Data collection

All snail egg-laying, embryo development, and female deaths were tracked daily for 766 days from Mar 2, 2023 to April 6, 2025. The first 343 days were at 27°C, then the remaining 425 days were at 22°C. Due to the extra time involved, the huge number of hatchlings and males were generally not tracked. Although a female genital papilla will appear to indicate a snail is anatomically female, we decided to track females from their first batch of eggs laid. Embryo development was only staged opportunistically when broods were abandoned or collected, following the diagrams in Lopez-Anido et al (2024). To limit the workload in data collection, shell length was only measured at the end of the experiment, thus analyses involving shell size were only analyzed along with other data collected within 90 days of shell measurement to account for shell growth.

### 2.4 Statistics

All data were manually checked for data entry errors, and any verifiably incorrect data was either corrected or removed accordingly. We found evidence of missing data that would artificially extent the time between lays, thus outliers were removed for the time between egg lays; this was done conservatively by only removing values above 5x the inter-quartile range to reduce type I errors.

To determine the variables that affect time between egg lays and number of egg capsules, generalized linear mixed-effects models with a Poisson distribution and a “bobyqua” optimizer were run. The bobyqua optimizer was used to help with mixed effect convergence. We used ANOVA model-testing to identify which random effect parameters and interactions should be included. Test parameters included in model testing: shell size, female identity, egg-laying date, temperature, female age, number of previous lays, and number of egg capsules laid. Female identity and the egg-laying date were always included as random effects.

To determine the variables that affect developmental timing, generalized linear mixed-effects models with a Poisson distribution were run with ANOVA model-testing to identify which random effect parameters and interactions should be included. Test parameters included in model testing: female identity, egg-laying date, temperature, and the developmental stage. Female identity and the egg-laying date were always included as random effects. We used a Tukey pairwise post-hoc analysis with estimated marginal means to determine which stages and temperatures could be distinguished statistically.

When comparing dish coatings for embryo survival outside of the egg capsule, we used a binomial distribution and had experimental replicate as a random effect. Values are reported as mean ± SD with an α = 0.05.

All statistics were run in R 4.5.3 (R Core team 2025) inside RStudio 2026.06.0 +242 (Posit Team 2026). Packages used include ggplot2 (Wickham 2016), dplyr (Wickham H et al. 2026), tidyr (Wickham H et al. 2025), lme4 (Bates D et al. 2015), emmeans (Lenth R & Piaskowki J 2026), and multcomp (Hothorn et al. 2008). All models were checked for overdispersion with a Pearson Chi-square dispersion, and effect sizes were reported as Incidence Rate Ratios (IRRs). The specific variables used in each test after removing non-significant dependant variables and resulting pair-wise tests are in supplementary table 1.

## 3 | RESULTS

### 3.1 Adult demographics

The longest-lived snails that are currently in our system (September 2026) have been females for 1170 days (3.2 years), although reproductive tracking stopped at a maximum age of 744 days. This is only a minimum age as there are still 10 animals that were laying eggs before tracking began, and this does not include their time prior to female maturity or tracking. The majority of adult mortality was attributed to human error. Shell length (longest dimension parallel to the foot) at first egg laying ranged from 7.8 mm – 19.3 mm (mean = 12.3 ± 1.7 mm, n = 253).

Two broods were tracked from laying to female maturity at 27°C, showing a minimum of ∼5 months from egg-to-egg. Of note, only four survived to lay eggs, taking 146-403 days (146, 239, 239, and 403 days) from being laid to mature females.

### 3.2 Broods and egg laying

#### 3.2.1 Time between lays

The time between when a female laid two broods ranged from 1 to 270 days (n = 3724 times between lays, n_females_ = 277) before removing outliers. The time between laying broods significantly increased as temperature decreased (Fig. 2A; β = -0.0798, IRR = 0.923, p < 0.001). At 27 °C, snails laid on average every 18 ± 6 SD days, while at 22 °C, they laid every 22 ± 7 SD days. The time between laying broods decreased significantly with age of the female, and the interaction was not significant. The large variation and broad confidence intervals suggest the effect of age on laying time was not a robust effect (Fig. 2B; β = 0.0004, IRR = 1.0004, p < 0.001). We reran these tests for a subset of data when shell sizes were available (shells measured in the last 90 days; Fig. 2C). This reduced the sample size (n = 373, n_females_ = 136) and temperature was no longer a significant effect (β = -0.13, IRR = 0.878, p = 0.077). The time between laying broods significantly decreased with shell size (Fig. 2C; β = -0.0714, IRR = 0.931, p < 0.001), and female age was still significant (β = -0.0004, IRR = 1.00, p < 0.007. However, the large variation, smaller sample size, and large confidence intervals suggest that the biological relevance of these results needs to be interpreted with caution. No interactions between temperature, female age, and/or shell size were significant.

**Figure 2.**
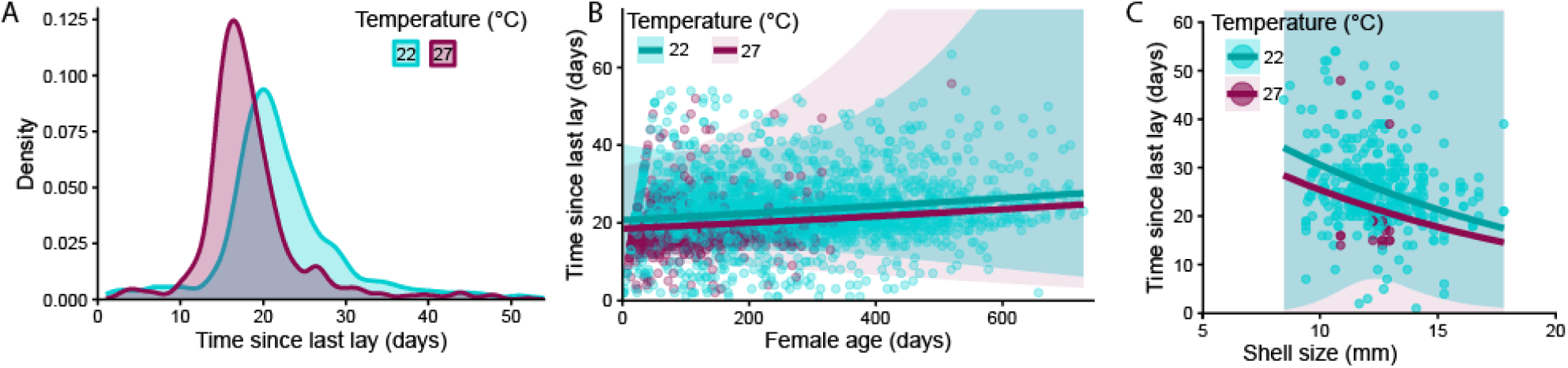
Time between laying broods. A) Density plot of time between lays of female C. atrasolea. B) The time between brood lays increased with female age. C) The time between laying broods decreased with shell size. Regression lines show significant GLMM relationship with 95% confidence intervals (shaded). Scatter points represent individual broods. 27°C (magenta) or 22°C (cyan).

#### 3.2.2 Brood output

Females laid multiple individual eggs (3 to 12 eggs; mean: 7 ± 2 eggs; n = 10) in a single egg capsule and lay several egg capsules in a single brood. Surprisingly, there was a significant direct relationship such that broods with more egg capsules laid had more eggs per capsule (R^2^ = 0.78, F_1,8_ = 28.63, p < 0.001). The number of egg capsules laid in a brood was used as a rough estimate of reproductive output and ranged from 1 to 15 with a mean of 7 ± 3 egg capsules (n = 1541 egg capsules, n_females_ = 235, Fig. 3A). The number of egg capsules produced by each female was not significantly affected by temperature (β = 0.053, IRR = 1.05, p = 0.112), and decreased significantly with female age, but only at 22°C because there was a significant interaction between temperature and female age (Fig. 3B; β_22°C_ = -0.0003, IRR_22°C_ = 1.00, p_22°C_ = 0.013). In the smaller dataset that included shell size (n = 101), the number of egg capsules increased significantly only with shell size (β = 0.07, IRR = 1.07, p = 0.015), temperature and female age were not significant factors (Fig. 3C).

**Figure 3.**
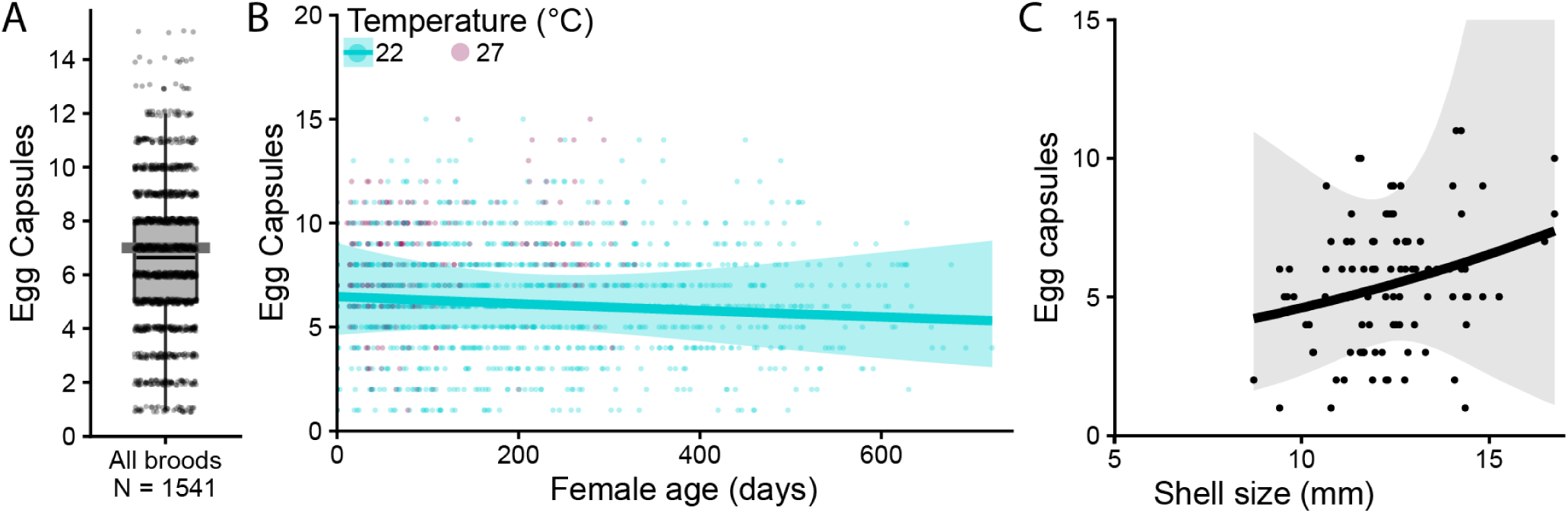
Number of egg capsules laid by a female in a single brood. A) Boxplot distribution of the number of egg capsules in every brood counted. Points: individual brood; grey line: median; black line: mean. B) The number of egg capsules laid in each brood decreased with female age, but only at 22°C. Linear regression (line) shows a significant GLMM relationship with 95% confidence intervals (shaded). Scatter points represent individual broods laid at 22°C (Cyan). C) The number of egg capsules laid in a brood increases with shell size. Regression line (black) shows significant GLMM relationship with 95% confidence intervals (shaded). Points:

### 3.3 Embryonic development

Development in *C. atrasolea* has been divided into four main stages: 1. Cleavage, cell division prior to gastrulation. 2. Ovoid, where the embryo is generally still oval-shaped with few visible features. 3. Organogenesis, where the embryo begins to elongate and have visible organs. 4. Veliger, where the larva has velar lobes and well-developed external features. Developmental rate increased with temperature (Fig. 4, Χ^2^ = 7.96, p = 0.005), such that by the early veliger stage, temperature had a significant effect on developmental rate. As a result, juveniles hatched 2 days faster at 27°C (22 ± 3 days) than at 22°C (24 ± 3 days). Most developmental stages overlapped in timing, although it was not possible to separate what degree of overlap was due to natural variability as opposed to the difficulty of distinguishing stages (Fig. 4, Χ^2^ = 3748.81, p < 0.001). In particular, the ovoid and organogenesis stages were difficult to discriminate between.

**Figure 4.**
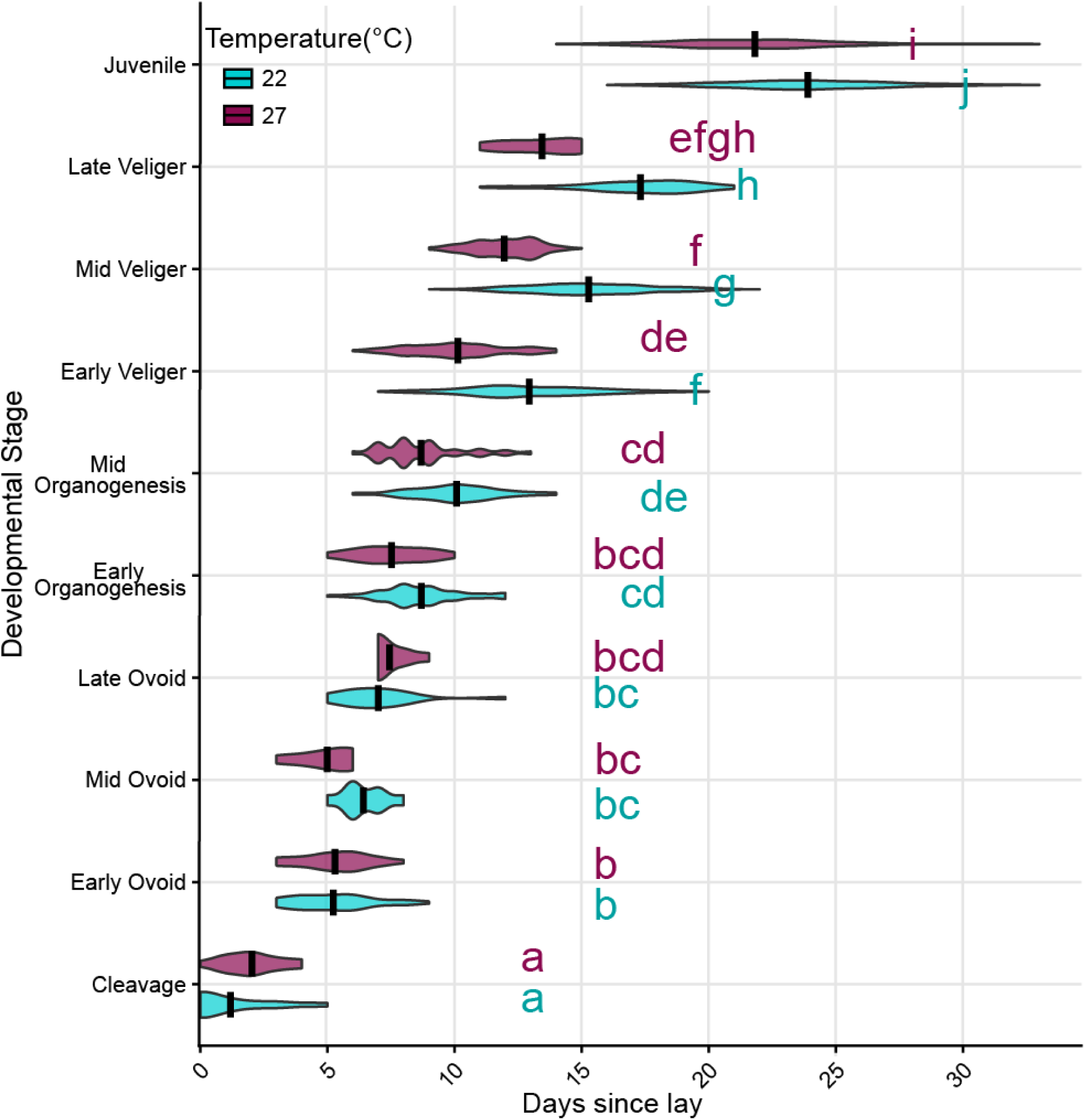
Timing of developmental stages at two temperatures, 22°C (Cyan), and 27°C (Magenta). Letters indicate significantly different stages from a Tukey’s pairwise post-hoc comparison of both stage and temperature; black lines indicate means.

#### 3.3.1 Raising embryos outside of the egg capsule

Embryos and larvae are particularly delicate in *C. atrasolea* outside of the egg capsule and extra care, including coating containers, was essential for their survival. There was substantial variation in embryo survival within treatments suggesting that factors other than dish coating have a large effect on survival, but there were significant differences between some treatments (Χ^2^ = 15.33; p = 0.009). Gelatin-coated dishes had the best hatchling survival (83 ± 14% survival, Fig. 5A) and both gelatin coating (Odds Ratio (OR)= 6.64, p = 0.015), and the bleached (no coating) control (OR = 2.93, p = 0.049) had significantly better hatching rates than new plastic dishes. Surprisingly, survival in bleach-cleaned dishes with no other coating was comparable with BSA or Agarose coated dishes, while new dishes were generally worse. While survival was tracked throughout development, we also analyzed survival to six days as the earliest stage for biomineralization and for comparison with dish coatings reported in Batzel et al (2025). We found no significant difference in survival to six days (Χ^2^ = 5.37, p = 0.37), although those reared in wells with agarose coating had a marginally better mean survival (94 ± 6% survival for 6 days; Fig. 5B)

**Figure 5.**
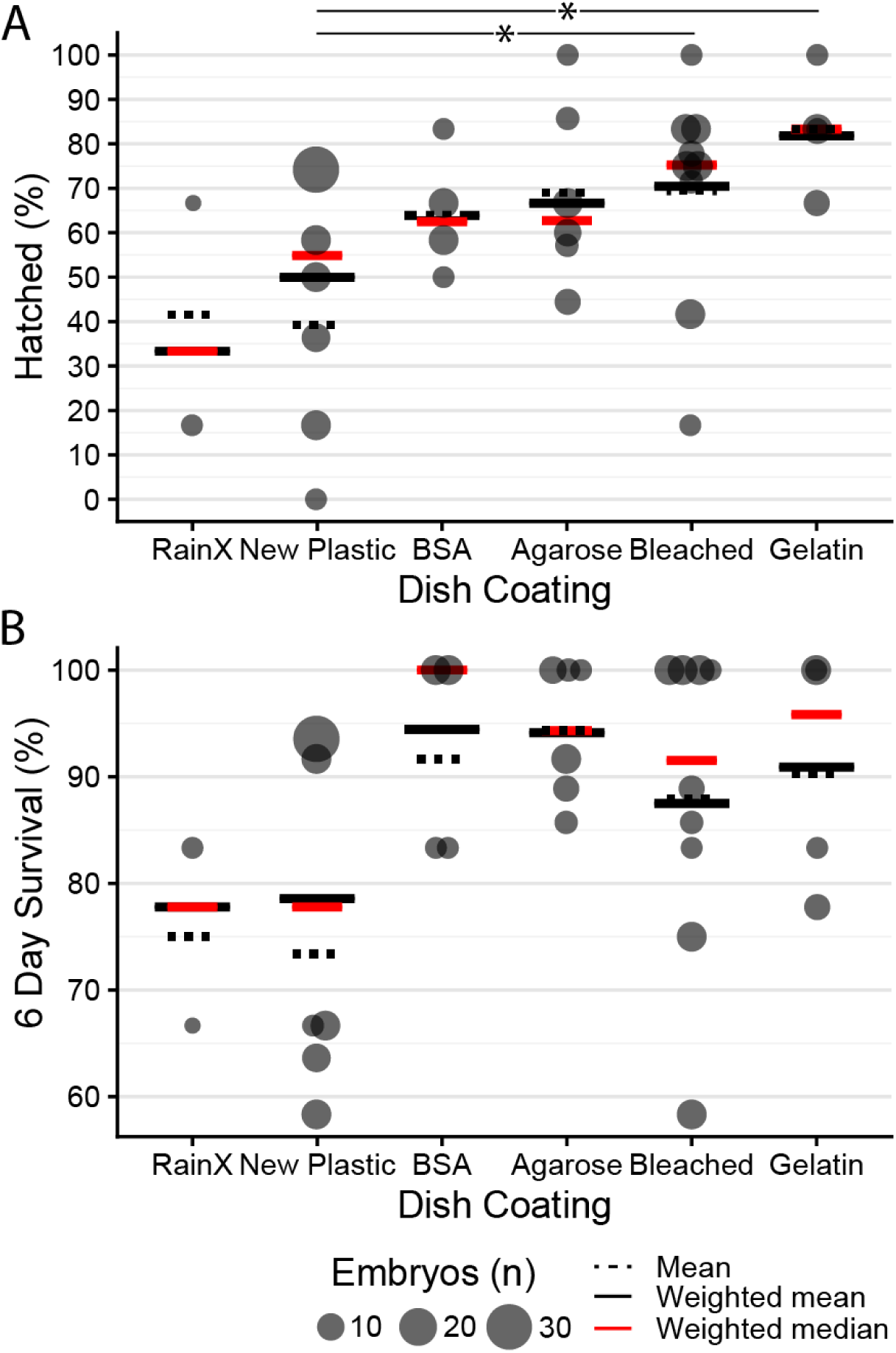
Developmental survival in different plastic dish coatings. A) Survival to hatching. B) Survival for 6 days. Each dot represents a single biological replicate, while the size of the dot represents the number of individuals in each replicate. *: significant difference between treatments; black line: weighted mean accounting for differences in sample size. Red line: weighted median accounting for the high degree of variation between replicates. Dashed line: The unweighted mean.

## 4 | DISCUSSION

Here, we present a continuous record of *C. atrasolea* laboratory culture, reared without any specialized equipment. Females produced broods throughout the year, laying a new brood approximately every 3 weeks when reared at room temperature, with eggs hatching 3.5 weeks later, and with incubation times faster when reared under warmer conditions. Larger females generally produced more egg capsules per brood but did so more slowly than smaller females, but when accounting for shell size, older females laid fewer egg capsules more slowly than younger.

Our findings align with and add details to previously reported husbandry, reproductive, and life history details for this species, which has become an increasingly important model system in developmental, evolutionary, and biomineralization research (Henry et al. 2010, 2017, Henry & Lyons 2016, Lyons & Henry 2022). Using *Crepidula atrasolea* has some major advantages over other molluscan systems, such as short generation times, year-round availability, ease of culture, and a growing collection of resources for developmental, molecular, and genetic studies.

### 4.1 Husbandry and culture optimization

Previous rearing efforts raised *C. atrasolea* in modified 50 mL ‘Falcon’ tubes (Henry et al. 2017); the shift to raising adults in shallow, flat-bottomed Petri-dishes improved attachment and shell morphology because shells grew flat and snails adhered more easily to their container (Batzel et al. 2025). We also found that the flipper tool constructed from a bent forcep (Fig. 1C) made a huge difference in the amount of precision possible for releasing snails. We found this shape made an excellent pry tool with a built-in flat surface to better wedge under the apex. We also found that encouraging users to dig ‘down’ under the apex and to scrape into the Petri dish surface during flipping reduced the number of snails impaled by new users. In the Petri dishes, snails were easier to flip in a small amount of water which leaves the egg capsules floating and easier to grab. It is also important to press down on the front of the shell gently to ensure the female doesn’t slide forward and crush the eggs.

Embryos and larvae were very robust and easy to raise when maintained inside the egg capsule. Although we changed their P/S-FASW weekly, that was likely unnecessary. While the female was more than capable of raising the brood to hatching, it was important to remove egg capsules and raise them in a separate dish to maintain cleaner conditions prior to hatching; in particular, an excess of ciliates could overwhelm and kill hatchlings. Once hatched, juvenile survival was much higher when fed live cultured T.iso algae rather than Phyto-Feast live (Reef Supplies), likely because Phyto-Feast is stored in a preservative and the algae are stripped of their cilia and thus sink quickly, fouling the container. Live algae like T.iso continue to swim, allowing more continuous filter feeding, and increases growth rate in juvenile clams (Espinosa & Allam 2006). However, if algal culturing is not feasible, Phyto-Feast live is an excellent commercial feed, although in that case we would recommend cleaning more frequently and thoroughly.

### 4.2 Developmental staging

We staged embryos according to the published staging for *C. atrasolea* (Lopez-Anido et al. 2024). However, we found that greater description was required to distinguish between the stages; students struggled to stage live embryos and larvae correctly, likely leading to a lot of the variation seen in our developmental timing data. We could not reconcile with the staging used in Batzel et al. (2025) because of the limited images and seemingly different developmental times when compared to our embryos also raised at 27°C. To that end, we created a staging key (Fig. 6, Table 1) for quick identification with a dissection microscope. While most staging can be done under the female, the earliest stages are particularly difficult to distinguish without removing the egg capsules from the female.

**Figure 6.**
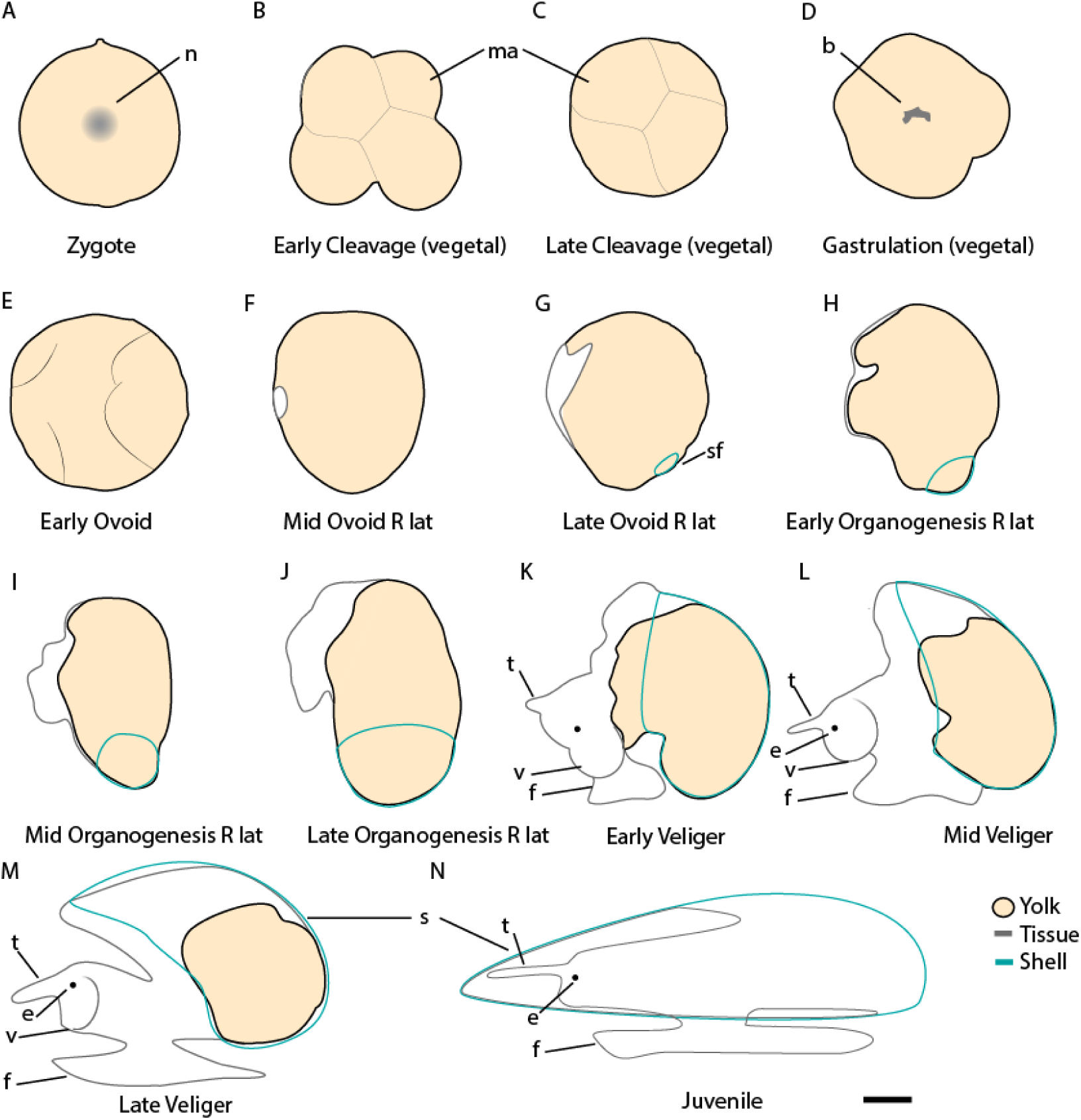
C. atrasolea staging diagrams. All are right lateral images except cleavage and gastrulation, which are vegetal. b: blastopore; e: eye; f: foot; ma: macromere; n: nucleus; s: shell; sf: shell field; t: tentacle; v: velar lobe; scale bar: 100 µm.

**Table 1.**
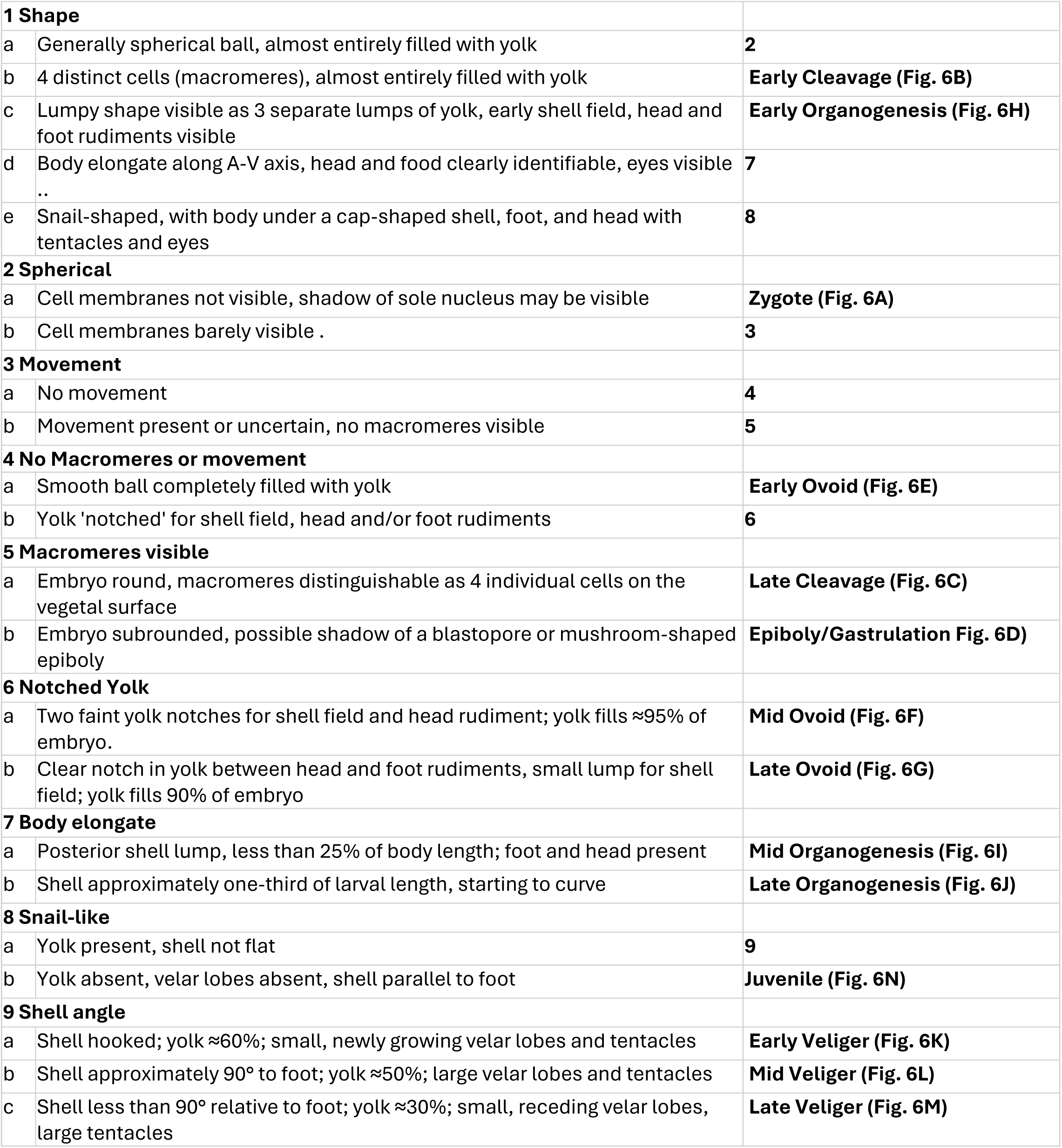
C. atrasolea staging key from zygote to juvenile. Diagrams of each stage in are Fig. 6. The staging key is not in arranged in order of development, but rather in a stepwise flow of observations.

| **1 Shape** |  |  |
|---|---|---|
| a | Generally spherical ball, almost entirely filled with yolk | **2** |
| b | 4 distinct cells (macromeres), almost entirely filled with yolk | **Early Cleavage (Fig. 6B)** |
| c | Lumpy shape visible as 3 separate lumps of yolk, early shell field, head and foot rudiments visible | **Early Organogenesis (Fig. 6H)** |
| d | Body elongate along A-V axis, head and food clearly identifiable, eyes visible .. | **7** |
| e | Snail-shaped, with body under a cap-shaped shell, foot, and head with tentacles and eyes | **8** |
| **2 Spherical** |  |  |
| a | Cell membranes not visible, shadow of sole nucleus may be visible | **Zygote (Fig. 6A)** |
| b | Cell membranes barely visible . | **3** |
| **3 Movement** |  |  |
| a | No movement | **4** |
| b | Movement present or uncertain, no macromeres visible | **5** |
| **4 No Macromeres or movement** |  |  |
| a | Smooth ball completely filled with yolk | **Early Ovoid (Fig. 6E)** |
| b | Yolk 'notched' for shell field, head and/or foot rudiments | **6** |
| **5 Macromeres visible** |  |  |
| a | Embryo round, macromeres distinguishable as 4 individual cells on the vegetal surface | **Late Cleavage (Fig. 6C)** |
| b | Embryo subrounded, possible shadow of a blastopore or mushroom-shaped epiboly | **Epiboly/Gastrulation Fig. 6D)** |
| **6 Notched Yolk** |  |  |
| a | Two faint yolk notches for shell field and head rudiment; yolk fills ≈95% of embryo. | **Mid Ovoid (Fig. 6F)** |
| b | Clear notch in yolk between head and foot rudiments, small lump for shell field; yolk fills 90% of embryo | **Late Ovoid (Fig. 6G)** |
| **7 Body elongate** |  |  |
| a | Posterior shell lump, less than 25% of body length; foot and head present | **Mid Organogenesis (Fig. 6I)** |
| b | Shell approximately one-third of larval length, starting to curve | **Late Organogenesis (Fig. 6J)** |
| **8 Snail-like** |  |  |
| a | Yolk present, shell not flat | **9** |
| b | Yolk absent, velar lobes absent, shell parallel to foot | **Juvenile (Fig. 6N)** |
| **9 Shell angle** |  |  |
| a | Shell hooked; yolk ≈60%; small, newly growing velar lobes and tentacles | **Early Veliger (Fig. 6K)** |
| b | Shell approximately 90° to foot; yolk ≈50%; large velar lobes and tentacles | **Mid Veliger (Fig. 6L)** |
| c | Shell less than 90° relative to foot; yolk ≈30%; small, receding velar lobes, large tentacles | **Late Veliger (Fig. 6M)** |

### 4.3 Timing, temperature, and fecundity

With a very small sample size, we found the fastest egg-to-egg development time occurred in 146 days (4.8 months) at 27 °C, which matches well with previously reported 4-6 months (Henry et al. 2017). Although we only tracked four animals from two broods, there was a wide variation in development time (146-403 days). Our smallest reproductively mature female had a shell length of 7.8 mm, which matches well with previous reports that females start laying as small as 7 mm (Henry et al. 2017). We hypothesize that variations in egg-to-egg development time relates to density-dependent, intraspecific effects, as high densities of females can suppress the transition to sexual maturity in juveniles of other protogynous *Crepidula* species (Warner et al. 1996, Brante et al. 2016). All other variables were held constant, so differences in feeding, lighting, container, temperature, or water quality are unlikely causes.

We quantified the reproductive timing associated with maintaining *C. atrasolea* populations at room temperature (∼22°C) rather than the previously reported 27°C (Henry et al. 2017), as room temperature is easier to maintain outside of a specialized aquarium or incubator system. Females laid on average ∼20% less often, and embryos developed ∼10% slower than those maintained at 27°C, but with a large degree of variation. The 3-week lay rate and 22-day hatching rate we found at 22°C match well with what Henry et al. (2017) reported, with hatching occurring after 21-23 days at 20°C. Overall the snails are healthy at a wide range of temperatures, meaning they can be raised outside of an incubator.

Both size and age affected the rate of egg production and the number of egg capsules laid by females, although inter and intra-individual variation was very large. Once we accounted for shell size, older females produced fewer egg capsules per brood and had longer intervals between broods than younger females. Larger females laid more egg capsules more often. This relationship makes sense as larger snails have more physical space under the shell to brood more eggs, and generally larger animals have higher fecundity (Ramirez Llodra 2002).

The number of egg capsules laid generally matches that reported by Henry et al (2017), but we found many broods with few egg capsules (<5), and none of the large (20 capsule) broods reported previously (Collin 2000). This might relate to female size; there were very few large (>15 mm) snails in our population, likely due to the high density of females in our Petri-dishes. Batzel et al (2025) reported raising 4 females and 2 males per 60 mm Petri-dish, while we aimed for reduced animal care effort with about 10 females and at least the same number of males per 90 mm Petri-dish.

### 4.4 Raising experimental embryos outside of the egg capsule

A major challenge to using *C. atrasolea* is the difficulty in maintaining embryos and larvae after experimental manipulations like microinjection. The bare embryos are particularly delicate and do not survive well. While infection is common, the most difficult issue is that the embryos are extremely delicate and tear easily during manipulation, often lysing cells. We tested a range of protocols to optimize embryo survival and found that practice and expert handling were essential to avoid rupturing/tearing embryos, especially during water changes. Additionally, sterility was a critical factor in maintaining embryos outside the capsule; this includes containers, tools, and sterile seawater, but most importantly, removing contamination from the exterior of the egg capsule. They were easily killed by bacterial or fungal contamination, although ciliate contamination and subsequent predation was also a common issue. Ciliates were easiest to remove by thoroughly rinsing the egg capsules prior to opening them.

The second most important factor we found was reducing handling time as much as possible during the delicate stages of development outside the egg capsule. Specifically, this meant reducing the frequency of water changes to zero and minimising movement of the dishes by not checking them unless necessary during the most delicate stages. Any rocking of the embryos was likely to disrupt development, likely by lysing cells prior to gastrulation, even with very gentle water changes. The pH and salinity of the P/S-FASW did not change significantly over the 3 weeks from lay to hatching (+∼3ppt), so water changes were not necessary and the initial dose of antibiotics sufficiently knocked down bacterial contamination.

The most reliable coating to help embryos survive without adhering to dishes and tearing was 0.2% gelatin coating cross-linked to the plastic with PFA. Our biggest surprise came from good survival on reused plastics, as we had assumed new, sterile culture dishes would have the least possibility of contamination and most successful. However, bleaching the dishes may have altered the texture or chemistry of the plastic, possibly by removing the hydrophilic coating. Coatings applied to the reused dishes were reasonably successful at improving survival. Our results are comparable with Batzel et al (2025), who also found very high survival for 6 days with Gelatin, and that BSA survival dropped after the first several days. In our experiments, agarose coating was much more successful than for Batzel et al. (2025), likely due to methodological differences. The agarose coatings we applied were very thin whereas if they used thicker agarose pads, those adhered to the embryos over time, possibly because the texture of the agarose degraded over a few days. We briefly tried a hydrophobic coating RainX, which was very easy to use, however we were concerned about toxicity and did not pursue its efficacy. Overall, we would recommend using gelatin to coat plastic for embryo work, but agarose may be just as effective, especially if the embryos will not be fixed prior to hatching. Uncoated dishes had too much variation to be considered reliable.

### 4.5 Conclusion

Here we have quantified the effect of temperature, shell size, and female age on life history and developmental traits in *C. atrasolea*. Younger, larger females increase the rate of egg laying and the number of egg capsules laid. We also presented robust evidence that coating dishes with Gelatin is the best way to raise embryos to hatching outside of the egg capsule. Lastly, we presented a more descriptive developmental key for staging and comparison.

## ACKNOWLEDGEMENTS

We would like to thank the students who helped collect this data: Arveen Barn, Kazma Faheem, Nauman Qureshi, Dean Wiebe, Abby York. We would also like to thank Jessica Thoroughgood for her thoughtful comments on the manuscript, and Jon Henry and Deirdre Lyons for their ongoing support in using *C. atrasolea*. Lastly, we would like to thank Ken Wilson for teaching us how to raise and maintain live algae cultures.

## AUTHORS’S CONTRIBUTIONS

HK and LD performed and analyzed the egg capsule removal experiments, DC analyzed the husbandry data, LBW and LD piloted data collection, ML pioneered this technique and taught us everything we needed to start. NBW wrote the manuscript, conceptualized the project, and was involved in all stages of experiments.

## DATA AVAILABILITY

All of the data is available upon request from the corresponding author.

## REFERENCES

Bates D, Maechler M, Bolker B, & Walker S 2015. Fitting Linear Mixed-Effects Models Using lme4. J. Stat. Software 67: 1–48.

Batzel G, Wang Y, Bock A, Chen E, Neal S, Lopez-Anido RN, Lee Y, Tjeerdema E, Ignatoff E, Patil T, Ramirez G, Lesoway MP, Hamdoun A, & Lyons DC 2025. CRISPR/Cas9 Knockout of Shell Matrix Protein 1 in the Slipper-Snail *Crepidula atrasolea*. Journal of Experimental Zoology Part B: Molecular and Developmental Evolution 344: 266– 283.

Brante A, Quiñones A, & Silva F 2016. The relationship between sex change and reproductive success in a protandric marine gastropod. Sci Rep 6: 29439.

Clancy M, Wade IS, & Young JJ 2023. Facile methods for reusing laboratory plastic in developmental biology experiments. Differentiation 130: 1–6.

Collin R 2000. Phylogeny of the Crepidula plana (Gastropoda: Calyptraeidae) cryptic species complex in North America. 78: 15.

Conklin EG 1897. The embryology of *Crepidula*. J Morphol 13: 1–226.

Gosselin LA 1993. A method for marking small juvenile gastropods. Journal of the Marine Biological Association of the United Kingdom 73: 963–966.

Guillard RRL 1975. Culture of Phytoplankton for Feeding Marine Invertebrates. In:Culture of Marine Invertebrate Animals: Proceedings — 1st Conference on Culture of Marine Invertebrate Animals Greenport. Smith WL & Chanley MH, eds., pp. 29–60. Springer US, Boston, MA.

Henry JJ, Collin R, & Perry KJ 2010. The Slipper Snail, *Crepidula*: An Emerging Lophotrochozoan Model System. Biol Bull 218: 211–229.

Henry JQ, Lesoway MP, & Perry KJ 2020. An automated aquatic rack system for rearing marine invertebrates. BMC Biology 18: 46.

Henry JQ, Lesoway MP, Perry KJ, Osborne CC, Shankland M, & Lyons DC 2017. Beyond the sea: *Crepidula atrasolea* as a spiralian model system. Int. J. Dev. Biol. 61: 479–493.

Henry JQ & Lyons DC 2016. Molluscan models: *Crepidula fornicata*. Current Opinion in Genetics & Development 39: 138–148.

Hothorn T, Bretz F, & Westfall P 2008. Simultaneous Inference in General Parametric Models. Biometrical Journal 50: 346–363.

Lenth R & Piaskowki J 2026. emmeans: Estimated Marginal Means, aka Least-Squares Means.

Lopez-Anido RN, Batzel GO, Ramirez G, Wang Y, Neal S, Lesoway MP, Goodheart JA, & Lyons DC 2024. The adult shell matrix protein repertoire of the marine snail *Crepidula* is dominated by conserved genes that are also expressed in larvae. BMC Ecology and Evolution 24: 120.

Lyons DC & Henry JQ 2022. Slipper snail tales: How *Crepidula fornicata* and *Crepidula atrasolea* became model molluscs. In:Emerging Model Systems in Developmental Biology. Goldstein B & Srivastava M, eds., pp. 375–399. Academic Press.

Mitchell DG, Edgar A, & Martindale MQ 2021. Improved histological fixation of gelatinous marine invertebrates. Front Zool 18: 29.

Posit Team 2026. RStudio: Integrated Development Environment for R.

R Core team 2025. R: A language and environment for statistical computing.

Warner RR, Fitch DL, & Standish JD 1996. Social control of sex change in the shelf limpet, *Crepidula norrisiarum*: size-specific responses to local group composition. Journal of Experimental Marine Biology and Ecology 204: 155–167.

Wickham H 2016. ggplot2: Elegant Graphics for Data Analysis. Springer-Verlag, New York.

Wickham H, François R, Henry L, Müller K, & Vaughan D 2026. _dplyr: A Grammar of Data Manipulation_.

Wickham H, Vaughan D, & Girlich M 2025. tidyr: Tidy Messy Data.

